# Small-Molecule Recognition by Intrinsically Disordered Proteins Using MARTINI 3: A Ligand-Water Scaling Approach

**DOI:** 10.64898/2026.11.30.770174

**Authors:** Bhupendra R. Dandekar, Biman Jana

## Abstract

Modeling small-molecule recognition by intrinsically disordered proteins (IDPs) remains challenging because ligand binding occurs through dynamic interaction ensembles rather than well-defined binding pockets. Here, we investigate IDP–ligand recognition using the MARTINI 3 coarse-grained force field together with interaction rebalancing strategies including protein–water scaling (PWS) and protein–protein scaling (PPS). Building on the PWS framework, we introduce a ligand-centric extension termed ligand–water scaling (LWS), in which ligand–water interactions are tuned to rebalance ligand solvation relative to protein–ligand interactions. Benchmarking seven ligands across three IDP systems identifies an optimal LWS factor of *λ* = 0.90, which reproduces dissociation constants (*K_D_*) in good agreement with reference values while preserving ligand affinity ranking and sequence-specific binding patterns. The optimized scaling parameter is transferable to additional IDP systems including full-length *α*-synuclein, c-Myc, p27*^Kip^*^1^, and A*β*-42, where simulations recover experimentally identified binding regions and reveal secondary interaction hotspots. These results demonstrate that minimal interaction rebalancing within MARTINI 3 enables quantitative modeling of IDP–ligand recognition. The proposed ligand–water scaling strategy provides a simple and transferable framework for studying ligand binding to disordered proteins.

## 1 Introduction

Intrinsically disordered proteins (IDPs) constitute a large and functionally important class of proteins that lack a stable tertiary structure under physiological conditions, instead populating heterogeneous ensembles of rapidly interconverting conformations.^1–3^ This intrinsic structural plasticity enables IDPs to perform key biological roles in cellular signaling, transcriptional regulation, and molecular recognition, often through transient, multivalent, and context-dependent interactions with diverse binding partners.^4–6^ At the same time, the absence of a well-defined folded structure presents substantial challenges for both experimental characterization and molecular simulation, particularly when attempting to describe thermodynamics, specificity, and mechanisms of small-molecule binding to disordered targets.^7–9^ Coarse-grained (CG) molecular dynamics (MD) simulations offer a powerful route to overcome these challenges by enabling the exploration of large conformational ensembles and long timescales inaccessible to all-atom models.^10,11^ Among available CG force fields, the MARTINI framework has become one of the most widely used due to its computational efficiency and transferable parametrization across proteins, lipids, nucleic acids, and small molecules.^12^ The recently introduced MARTINI 3 force field incorporates refined bead types and interaction parameters, leading to improved representation of protein secondary structure and solvation compared to earlier MARTINI versions.^13^ Nevertheless, multiple studies have demonstrated that default MARTINI 3 parameters tend to overstabilize intraprotein interactions in solution, resulting in overly compact ensembles for intrinsically disordered proteins when compared against experimental observables such as small-angle X-ray scattering and single-molecule spectroscopy measurements.^14,15^ To address this imbalance, several interaction-rebalancing strategies have been proposed. One such approach increases protein–water nonbonded interaction strengths, thereby enhancing solvation and expanding IDP ensembles into improved agreement with experimental data.^16,17^ An alternative strategy involves reducing protein–protein interaction strengths within MARTINI 3, directly counteracting excessive self-association while leaving solvent interactions unchanged. ^18^ These approaches—referred to here as protein–water scaling (PWS) and protein–protein scaling (PPS)—have been shown to substantially improve conformational ensemble properties of disordered and flexible proteins. However, their implications for small-molecule recognition, binding specificity, and thermodynamics have remained largely unexplored.

Very recently, a dedicated MARTINI3-IDP force field has been introduced, demonstrating improved agreement with experimental IDP ensemble properties across a broad range of disordered proteins and successfully capturing small-molecule binding for selected systems. ^19^ While highly promising, such reparameterized models represent one end of the modeling spectrum. In the present work, we explore a complementary strategy based on minimal interaction rescaling within standard MARTINI 3, aimed at isolating the physical determinants governing IDP–ligand recognition while retaining broad applicability and avoiding force-field redesign. Understanding small-molecule recognition by IDPs is of considerable biological and therapeutic relevance. Many IDPs are centrally involved in cancer, neurodegeneration, and cell-cycle regulation, and growing experimental evidence indicates that small molecules can recognize and modulate disordered regions by preferentially binding to transiently populated conformations or sequence-encoded interaction hotspots.^7,20,21^ For example, the C-terminal region of *α*-synuclein modulates aggregation propensity and mediates interactions with small molecules relevant to Parkinson’s disease pathology.^22,23^ Similarly, intrinsically disordered regions of the androgen receptor and the tumor suppressor p53 play critical roles in transcriptional regulation and oncogenic signaling, and have been shown experimentally to bind small molecules that alter their functional states.^24–26^

Here, we systematically investigate small-molecule recognition by IDPs using standard MARTINI 3 in combination with interaction-rebalancing strategies. Building on protein– water scaling (PWS), we introduce a ligand-centric extension termed ligand–water scaling (LWS), which is applied on top of the PWS framework, in which ligand–water interactions are gradually reduced to rebalance effective solvation relative to protein–ligand interactions. We identify an optimal LWS factor of 0.90 that yields binding specificity and dissociation constants in good agreement with experimental and simulation reference values. In parallel, we apply protein–protein scaling (PPS) with a scaling factor of 0.88, leaving ligand parameters unmodified, and recover comparable binding specificity and thermodynamic agreement. We benchmark these approaches on the C-terminal region of *α*-synuclein, N-terminal transactivation domain (NTD) of the androgen receptor (AR-NTD), and p53 transactivation domain I (p53-TAD), and demonstrate transferability by applying the optimized scaling strategies without further adjustment to full-length *α*-synuclein, c-Myc helix-loop-helix-leucine zipper (bHLH-LZ) domain, and N-terminal kinase inhibitory domain of p27 (p27-KID) of p27^Kip1^ and amyloid-*β*-42 (A*β*-42). Across all systems, our results show that modest, physically interpretable interaction rebalancing within standard MARTINI 3 is sufficient to capture selective IDP–ligand recognition, highlighting a general physical principle underlying binding to disordered proteins.

## 2 Methods

### 2.1 System Preparation

We selected three IDP–ligand systems for ligand–water scaling (LWS) optimization: the C-terminal region of *α*-synuclein, the androgen receptor (AR), and p53. These systems comprise a total of seven ligands: Ligand 47, Fasudil, Ligand 23, EPI-002, EPI-7170, LIG-1047, and LIG-1050. To assess the transferability of the optimized scaling parameters, we further considered four additional IDP–ligand systems: full-length *α*-synuclein, c-Myc, p27^Kip1^, and A*β*-42, together with seven ligands: Ligand 47, Fasudil, Ligand 23, 10074-A4, 10074-G5, SJ403, and SJ710. The atomistic starting conformations of full-length *α*-synuclein were obtained from Thomasen *et al.*,^14^ while those of the androgen receptor were taken from Zhu *et al.*^27^ The structure of p27^Kip1^ was obtained from the Protein Data Bank (PDB ID: 1JSU).^28^ Atomistic structures for the remaining IDPs were generated using AlphaFold.^29^ Coarse-grained structures and topologies for these IDP systems were generated using *martinize2.py*.^30^

Coarse-grained topologies for Ligand 47, Fasudil, Ligand 23, EPI-002, and LIG-1050 were directly adopted from the MARTINI3-IDP study.^19^ For the remaining ligands (EPI-7170, LIG-1047, 10074-A4, 10074-G5, SJ403, and SJ710), atomistic molecular dynamics simulations were first performed for 300 ns to obtain reference trajectories for parametrization. In parallel, coarse-grained ligand mappings were generated using either *AutoMartini3* ^31^ or through manual inspection. The optimized bead mappings and bead-type assignments for the small-molecule ligands are shown in Figure S1. Bonded parameters for the ligand topologies were subsequently derived from the atomistic trajectories using the *–owntraj* option of the *Bartender* program.^32^ All bonded parameters were optimized to reproduce the corresponding atomistic bond, angle, and dihedral distributions. The resulting coarse-grained ligand models were validated by comparison with atomistic solvent-accessible surface area (SASA) values and logP estimates (see Supplementary Table S1).

### 2.2 Molecular Dynamics Simulations

All simulations were performed using GROMACS 2018^33^ with the MARTINI 3.0 force field using the protein–water scaling (PWS)^14^ and protein–protein scaling (PPS)^18^ variants. Initially, the protein (or IDP) was placed at the center of the simulation box, and ligands were positioned at least 3 nm away from the protein to avoid initial contacts. The simulation box was subsequently solvated with MARTINI water and neutralized with counterions at the appropriate salt concentration (Na^+^ and Cl*^−^*). Detailed system-specific simulation parameters are provided in Table S2.

Energy minimization was carried out using the steepest descent algorithm for 5000 steps. Systems were then equilibrated in the NVT ensemble for 1 ns with a time step of 10 fs using the Berendsen thermostat.^34^ This was followed by NPT equilibration for 5 ns and 10 ns with time steps of 10 fs and 20 fs, respectively, using the velocity-rescaling thermostat ^35^ and the Parrinello–Rahman barostat.^36^ Nonbonded interactions were treated using the standard MARTINI interaction scheme with a cutoff of 1.2 nm. Production simulations were subsequently performed with a time step of 20 fs using the velocity-rescaling thermostat at 300 K and the Parrinello–Rahman barostat at 1 bar. Trajectories were saved every 200 ps. Additional simulation details are summarized in Table S2 and Table S3.

For the estimation of contact probabilities, residence times, and *K_D_*, a scaling factor of 3 was applied to convert coarse-grained simulation time to the corresponding atomistic timescale. A ligand was considered bound when it approached within a cutoff distance of 7 Å from any protein bead and the contact persisted for at least 1.2 ns of atomistic time (equivalent to 400 ps of coarse-grained time).

The dissociation constant *K_D_* was estimated from the equilibrium populations of bound (*P_b_*) and unbound (*P_u_*) states according to

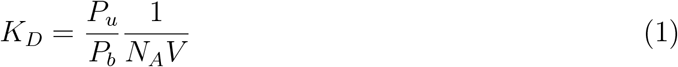

where *N_A_* is Avogadro’s number and *V* is the simulation box volume.

Statistical uncertainties in *K_D_* values were estimated as the standard error of the mean (SEM) computed from block averaging of independent trajectory segments. Residence times were calculated by identifying continuous binding events along the simulation trajectory. The duration of each continuous event satisfying the binding criterion defined above was recorded as the residence time of the ligand, and the reported value corresponds to the average over all binding events observed during the trajectory.

## 3 Results

### 3.1 Benchmarking Ligand–Water Scaling and Selection of the Optimal Scaling Parameter

To identify an optimal ligand–water scaling parameter, we benchmarked Ligand–Water Scaling (LWS) across a range of scaling factors (*λ* = 0.88–1.00) and compared the resulting dissociation constants (*K_D_*) against reference values for a diverse set of IDP–ligand systems. The benchmark set comprises seven ligands spanning weak to strong binders and three representative IDP systems: the C-terminal region of *α*-synuclein, the N-terminal transactivation domain (NTD) of the androgen receptor (AR), and p53 transactivation domain I. Together, these systems span diverse sequence compositions and ligand chemotypes and provide a stringent test of the consistency and transferability of the scaling approach (Figure. 1A).

**Figure 1:**
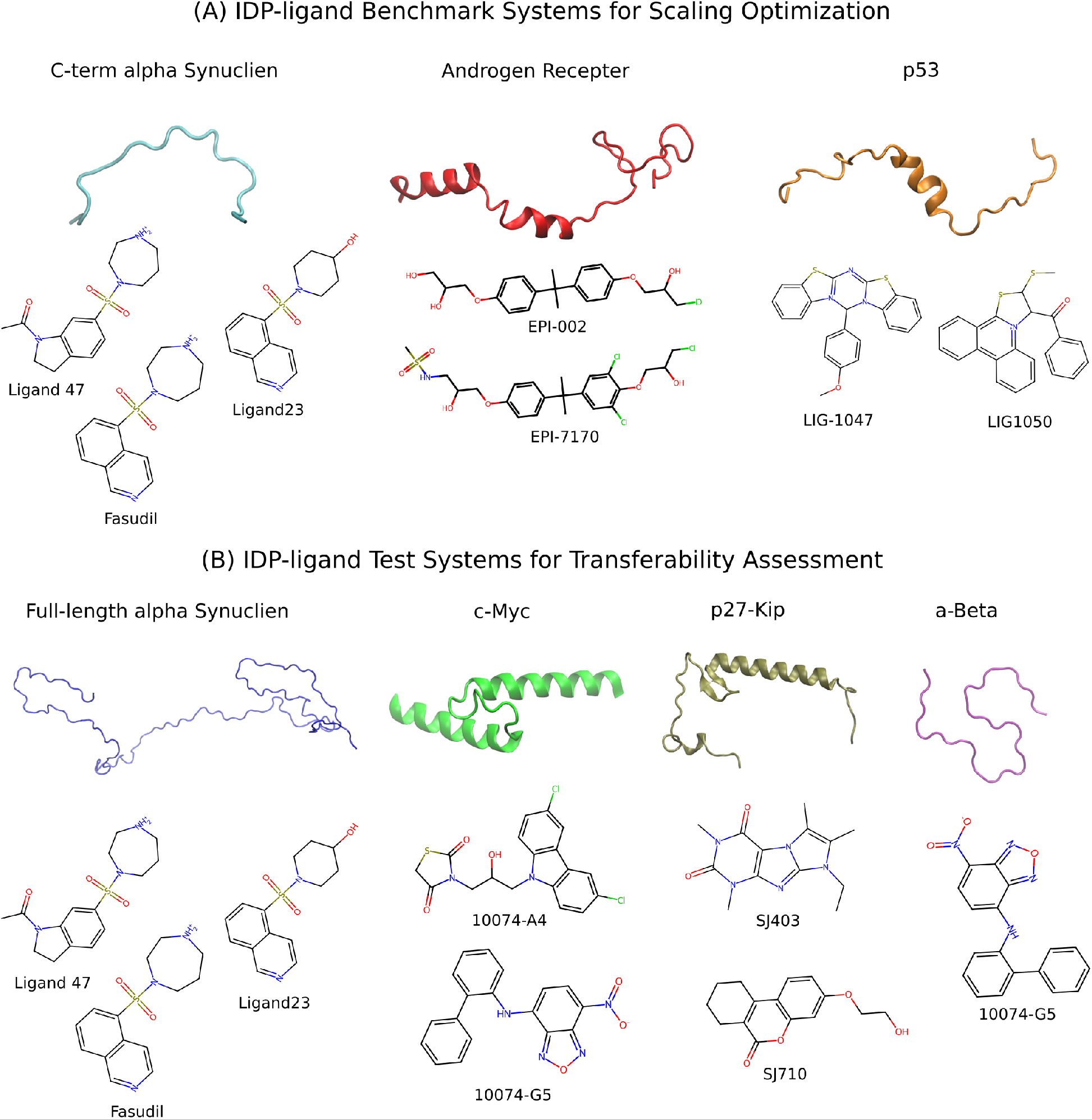
IDP–ligand systems used for (A) scaling optimization and (B) transferability assessment.

To ensure reliable estimation of binding affinities, we monitored the convergence of *K_D_* values as a function of simulation time. For all benchmarked systems, the cumulative *K_D_* estimates reached stable values within approximately 10 *µ*s of simulation time, indicating adequate sampling of binding and unbinding events. Representative convergence profiles for the C-terminal region of *α*-synuclein and full-length *α*-synuclein systems are shown in Figure. S2.

Across all ligands, the simulated dissociation constants exhibit a systematic and monotonic increase with increasing *λ*, reflecting progressively stronger ligand solvation and reduced binding affinity. At lower scaling values (*λ ≤* 0.88), ligand–water interactions are excessively weakened, leading to over-stabilized binding and underestimation of *K_D_*. Conversely, higher scaling values (*λ ≥* 0.94) overly favor ligand solvation, resulting in systematic overestimation of dissociation constants. For most ligands, LWS at *λ* = 0.90 yields simulated *K_D_* values closest to reference measurements, providing a balanced description across chemically diverse systems (Figure. 2A).

**Figure 2:**
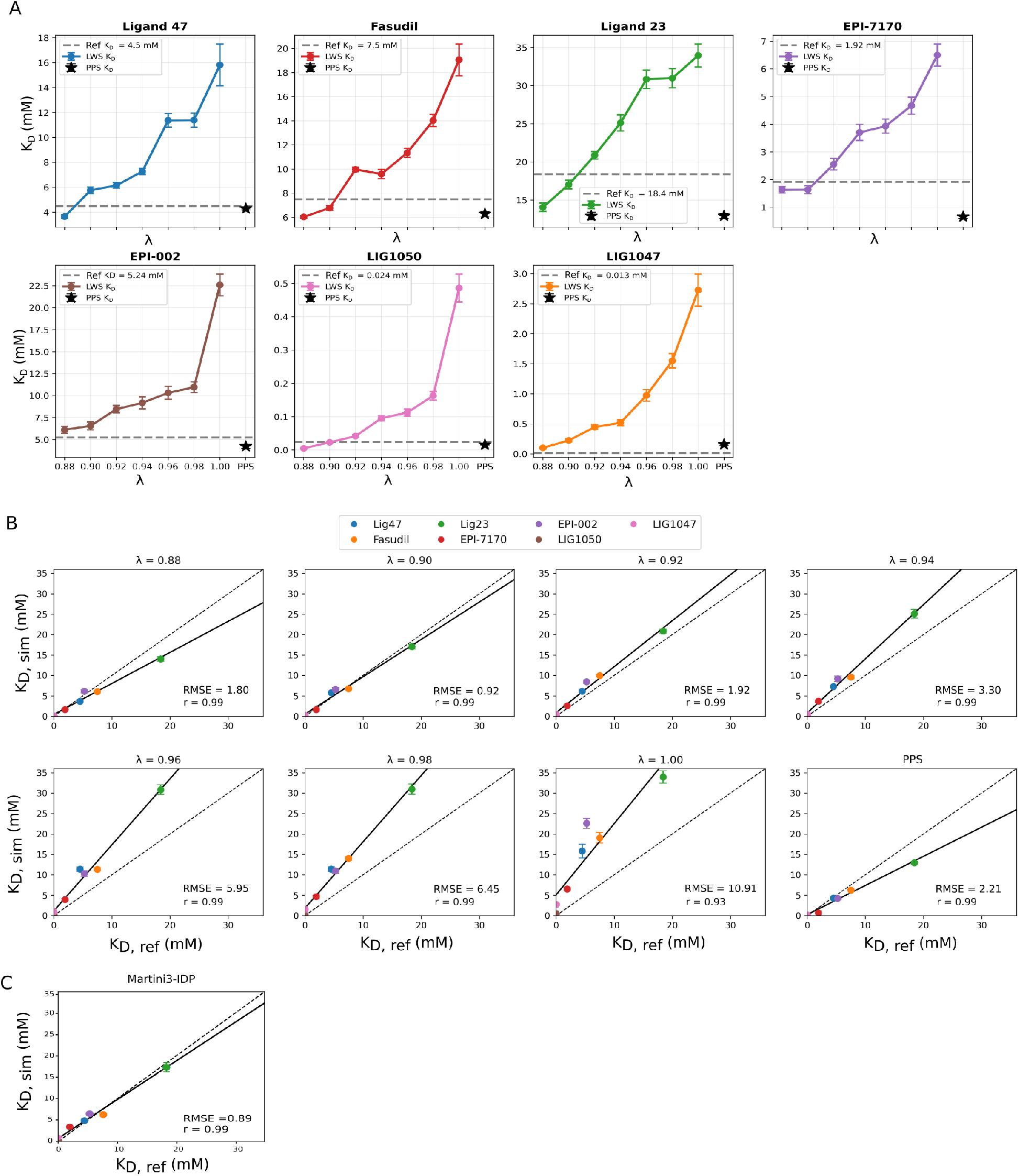
(A) Dependence of simulated dissociation constants (*K_D_*) on the coupling parameter LWS *λ* for seven ligands and PPS. Points show LWS-derived *K_D_* values (mean *±* SEM), dashed lines indicate reference *K_D_*, and black stars denote PPS (*K_D_*) estimates. (B) Correlation between simulated (*K_D_*^sim^) and reference (*K_D_*^ref^) dissociation constants at different LWS *λ* values and for the PPS method. Solid lines represent linear regressions, dashed lines indicate ideal agreement, and Pearson correlation coefficients (*r*) are shown for each panel.

To further assess global performance, we examined the correlation between simulated and reference *K_D_* values across all ligands for each *λ* value and for PPS (Figure. 2B). High Pearson correlation coefficients (*r ≈* 0.99) are observed for *λ* values between 0.88 and 0.98, indicating that the relative ligand ranking is preserved over a broad range of scaling parameters.

Beyond correlation, the relative position of the linear regression with respect to the ideal agreement line (*K_D_*^sim^ = *K_D_*^ref^) reveals systematic binding biases. At lower scaling values (e.g., *λ* = 0.88), the regression line lies slightly below the ideal line, indicating underestimation of *K_D_* and correspondingly over-stabilized binding. As *λ* increases, the regression line progressively shifts above the ideal line, reflecting systematic overestimation of *K_D_* and underbinding due to excessively favorable ligand solvation. This effect becomes most pronounced at *λ* = 1.00, where both the deviation from ideal correspondence and a reduction in correlation (*r* = 0.93) are observed. Among all tested values, *λ* = 0.90 minimizes systematic bias, with the regression line closely aligned with the ideal agreement line while maintaining high correlation.

Protein–Protein Scaling (PPS) provides an additional reference point for the benchmarking analysis. The regression line for PPS lies slightly below the ideal agreement line, indicating a tendency to underestimate *K_D_* values and therefore predict somewhat stronger binding. Nevertheless, the dissociation constants obtained from PPS are in close agreement with those derived from LWS at *λ* = 0.90, supporting the physical plausibility of this scaling choice and indicating consistency between ligand-centric and protein-centric scaling approaches.

Taken together, these results establish LWS at *λ* = 0.90 as the optimal ligand–water scaling parameter for subsequent analyses. This value provides a robust compromise between accuracy and stability, preserves ligand affinity ranking across diverse systems, and yields dissociation constants consistent with both reference measurements and alternative scaling strategies. Accordingly, LWS at *λ* = 0.90 is adopted for all further transferability studies.

Figure. 3 summarizes residue-level contact probabilities and corresponding binding affinities obtained using LWS (*λ* = 0.90) and Protein–Protein Scaling (PPS) for the benchmark IDP–ligand systems. Residue-wise contact probabilities together with dissociation constants (*K_D_*) were analyzed to relate microscopic contact behavior to macroscopic binding affinities.

**Figure 3:**
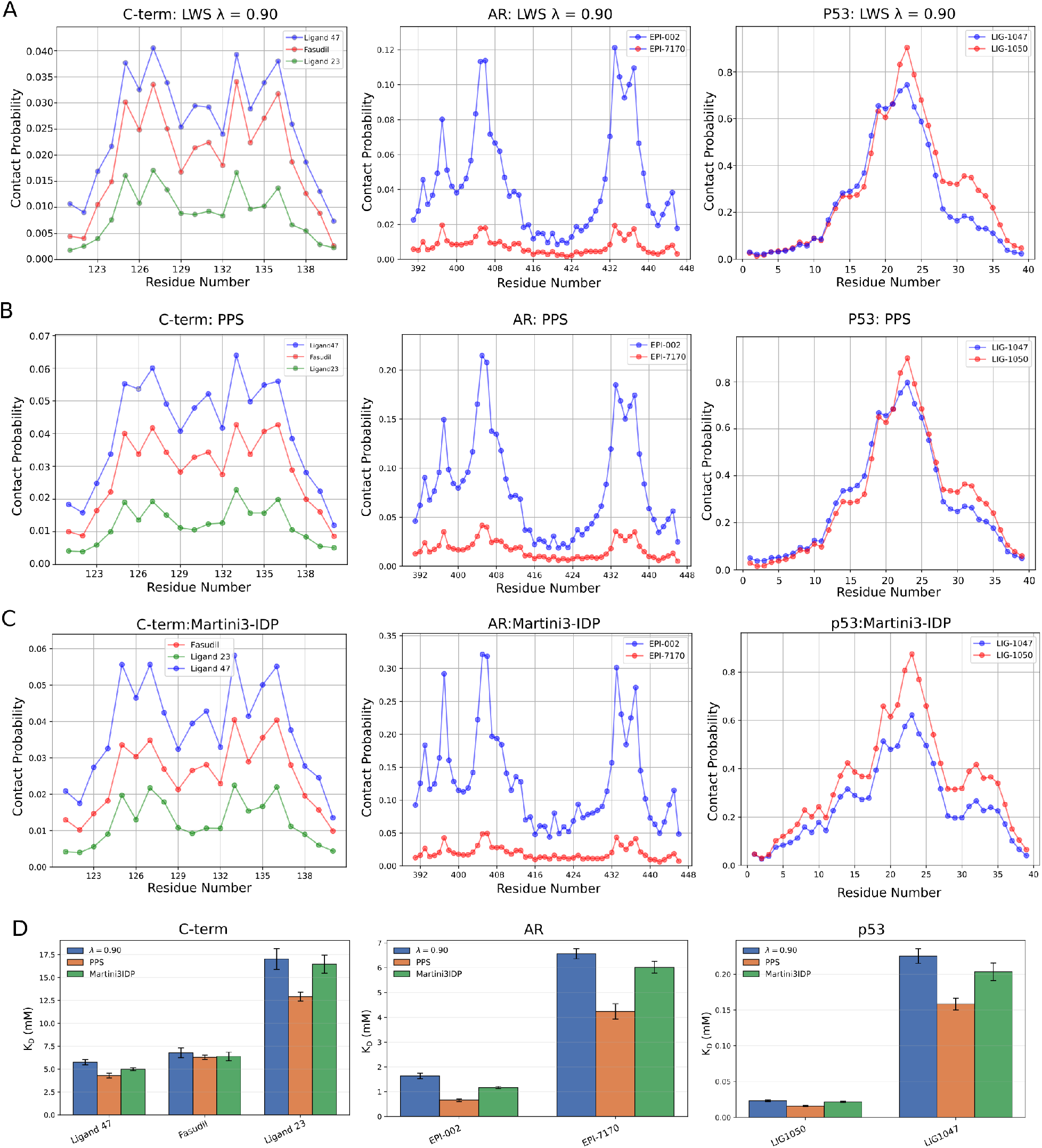
Comparison of IDP-ligand contact probabilities and binding affinities under LWS and PPS scaling. (**A**) Residue-wise protein-ligand contact probabilities obtained using Ligand–water Scaling (LWS) at varying *λ* for the C-terminal region of *α*-synuclein (left), androgen receptor (center), and p53 (right). (**B**) Corresponding contact probability profiles obtained using Protein–Protein Scaling (PPS). (**C**) Comparison of dissociation constants (*K_D_*, mean *±* SEM) derived from LWS (*λ*) and PPS simulations for each IDP-ligand system.

For the C-terminal region of *α*-synuclein, LWS produces ligand-specific contact probability profiles with pronounced peaks in the acidic C-terminal segment, primarily between residues 124–128 and 132–136. Among the three ligands, Ligand 47 exhibits the highest contact probabilities, followed by Fasudil and Ligand 23, indicating progressively weaker interactions. Application of PPS preserves these contact hotspots while uniformly increasing contact probabilities along the sequence. This strengthening of residue-level contacts is accompanied by systematically lower *K_D_* values under PPS for all ligands, while maintaining the affinity ordering (Ligand 47 *<* Fasudil *<* Ligand 23).

In the androgen receptor system, LWS identifies two dominant contact regions spanning residues 398–410 and 430–440. Both EPI-002 and EPI-7170 interact with these regions, with EPI-7170 exhibiting consistently higher contact probabilities across both segments. PPS further strengthens contacts within the same regions without altering their spatial distribution, resulting in a pronounced reduction in *K_D_* values for both ligands. Importantly, the relative binding affinities remain unchanged, with EPI-7170 consistently exhibiting stronger binding than EPI-002 under both scaling schemes (EPI-7170 *<* EPI-002).

For the p53 system, LWS reveals a localized binding region centered around residues 15–28 for both LIG-1047 and LIG-1050. LIG-1050 displays slightly higher and broader contact probability peaks than LIG-1047 (LIG-1050 *<* LIG-1047). Under PPS, contact probabilities within this region are further amplified while the binding segment remains unchanged. Correspondingly, PPS yields lower dissociation constants for both ligands relative to LWS, with the relative affinity ranking preserved.

Across all benchmark systems, both LWS at *λ* = 0.90 and PPS preserve ligand affinity ordering. Similarly, PPS consistently enhances protein–ligand contact probabilities relative to LWS while preserving residue-level contact patterns and ligand-specific binding modes. These increases in microscopic contact persistence translate directly into reduced *K_D_* values without altering ligand affinity ordering. Together, these results demonstrate that LWS at *λ* = 0.90 and PPS provide a robust and physically consistent description of binding strength across diverse IDP–ligand systems, establishing a reliable benchmark for subsequent transferability analyses.

### 3.2 Transferability of the Optimized Scaling and Site-Specific Ligand Binding

To examine how different scaling strategies modulate protein–ligand interactions, we analyzed residue-level contact probabilities, ligand residence times, and dissociation constants (*K_D_*) for full-length *α*-synuclein interacting with three ligands (Ligand 47, Fasudil, and Ligand 23) under Ligand–Water Scaling (LWS) at *λ* = 0.90 and Protein–Protein Scaling (PPS).

Under LWS, residue-wise contact probability profiles reveal ligand-specific interaction patterns along the *α*-synuclein sequence. Ligand 47 and Fasudil preferentially interact with the C-terminal region (residues 110–140), whereas Ligand 23 does not show a pronounced preference for this region. Among the ligands, Ligand 47 exhibits the highest contact probabilities, followed by Fasudil and Ligand 23 (Ligand 47 *<* Fasudil *<* Ligand 23), indicating progressively weaker interactions. These differences reflect ligand-dependent binding strengths while preserving a common interaction hotspot for Ligand 47 and Fasudil, consistent with previous experimental and simulation studies.^19,37^

Application of PPS preserves the spatial distribution of interaction hotspots observed under LWS but leads to a systematic increase in contact probabilities across most residues for all ligands. Importantly, PPS enhances the magnitude of protein–ligand contacts without altering the underlying binding modes or residue preferences, suggesting that the scaling primarily strengthens interactions rather than introducing new binding patterns.

Consistent with the increased contact probabilities, PPS results in lower dissociation constants compared to LWS for all three ligands while maintaining the same relative affinity ordering (Ligand 47 *<* Fasudil *<* Ligand 23).^37^ This indicates that the enhanced microscopic interactions under PPS translate directly into stronger effective binding at the macroscopic level.

Analysis of ligand residence time distributions further supports this interpretation. Under LWS, ligand binding is characterized by predominantly short-lived interactions with occasional longer residence events, with Ligand 47 displaying the longest average residence time and Ligand 23 the shortest (Figure. 4C). PPS shifts the residence time distributions toward longer binding events for all ligands, resulting in increased average residence times. This stabilization of binding dynamics provides a mechanistic basis for the reduced *K_D_* values observed under PPS.

**Figure 4:**
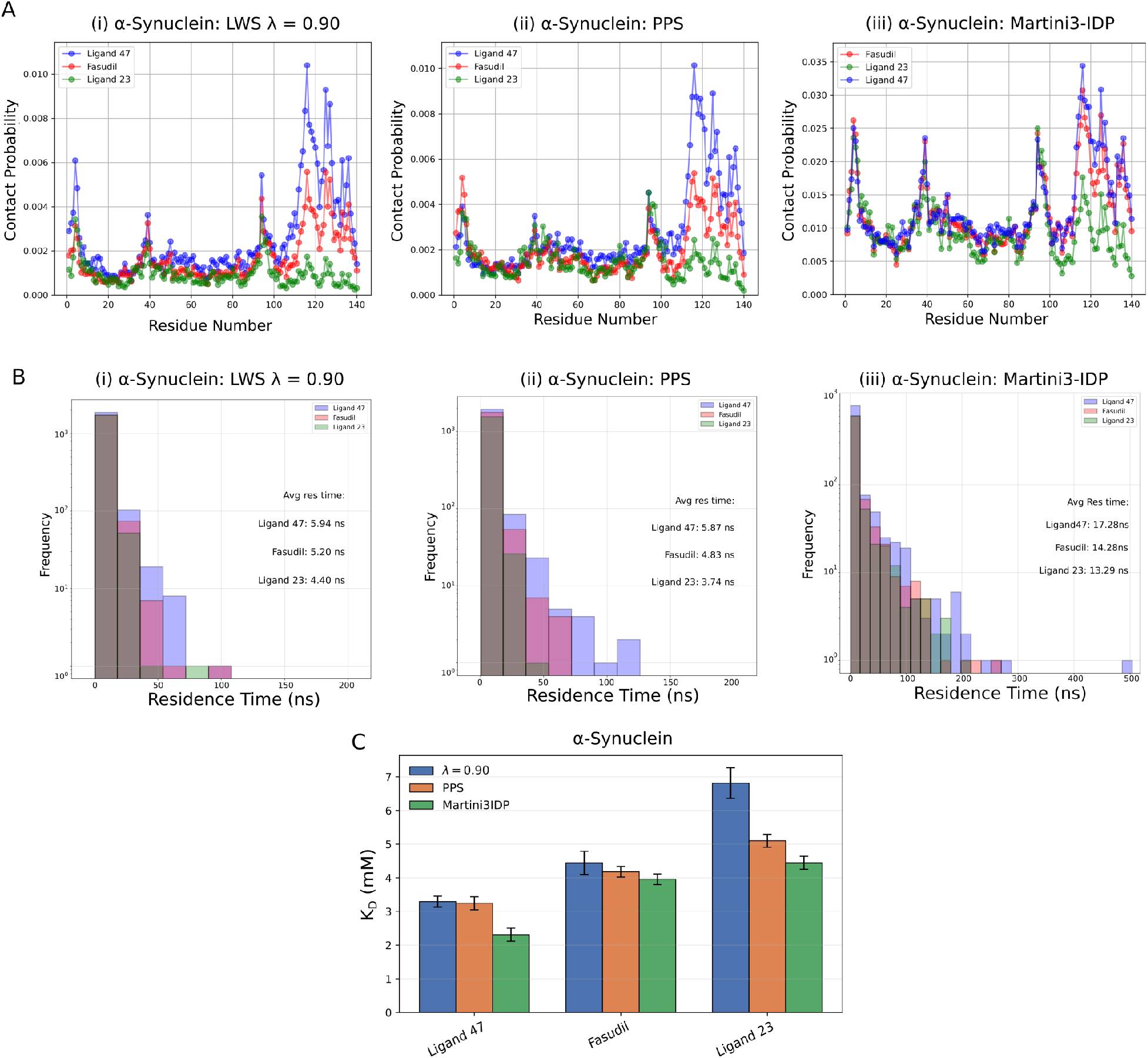
Comparison of *α*-synuclein–ligand interactions under LWS and PPS scaling. (**A**) Residue-wise protein–ligand contact probabilities for *α*-synuclein obtained using LWS at *λ* = 0.90 (left) and PPS (right) for Ligand 47, Fasudil, and Ligand 23. (**B**) Dissociation constants (*K_D_*, mean *±* SEM) derived from LWS (*λ* = 0.90) and PPS simulations for the three ligands. (**C**) Distributions of ligand residence times for *α*-synuclein under LWS (left) and PPS (right), with average residence times indicated for each ligand.

Overall, these results demonstrate a coherent relationship between residue-level contact probabilities, ligand residence times, and binding affinities. PPS consistently enhances interaction persistence and binding strength while preserving ligand-specific interaction patterns, highlighting its effectiveness as a physically consistent scaling approach for modeling *α*-synuclein–ligand interactions.

### 3.3 Site-Specific Binding and Identification of Secondary Interaction Hotspots

To further assess the transferability of the optimized Ligand–Water Scaling (LWS, *λ* = 0.90), we analyzed residue-wise protein–ligand contact probabilities and dissociation constants (*K_D_*) for three independent IDP systems: c-Myc, p27-Kip, and A*β*-42. For each system, contact probability profiles obtained under LWS were compared with those from Protein–Protein Scaling (PPS) to evaluate the consistency of binding modes and affinity trends.

In the c-Myc system, LWS reveals two principal interaction regions spanning residues 364–380 and 390–404, which are sampled by both ligands, 10074-A4 and 10074-G5 (Figure. 5A(i)). For 10074-G5, the N-terminal region (364–380) constitutes the primary binding site, exhibiting the highest contact probabilities and a sharply localized interaction centered around residues K371, R372, F374, and F375. In contrast, although 10074-A4 also shows maxima in both regions, its interaction profile is more diffuse, with broadly distributed contacts across residues 364–404 and additional contributions from residues K392, V393, V394, I395, and L396 in the C-terminal region, indicating a more delocalized binding mode. The C-terminal segment (390–404) therefore represents a secondary interaction region for 10074-G5, characterized by lower contact persistence and dominated by hydrophobic residues such as V394, I395, and L396, with additional contributions from basic residues including K392 and K397–K398. Key residues contributing to these interaction regions are summarized in Table 1.

**Figure 5:**
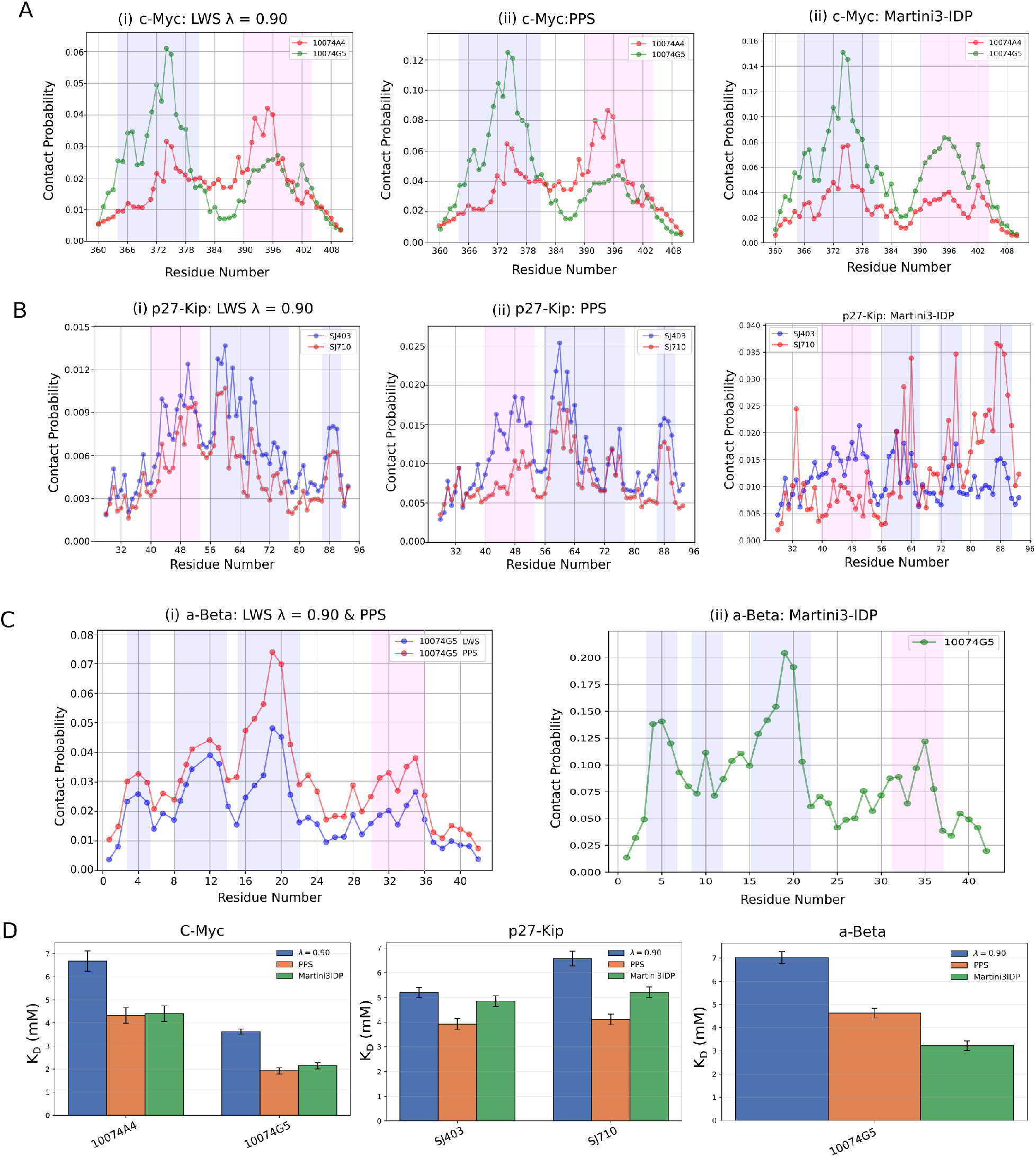
Transferability of optimized scaling and identification of site-specific binding and secondary interaction hotspots. (A) c-Myc interactions: (i) residue-wise contact probabilities under LWS, (ii) contact probabilities under PPS, and (iii) corresponding dissociation constants (*K_D_*, mean *±* SEM). (B) p27-Kip interactions: (i) LWS contact probabilities, (ii) PPS contact probabilities, and (iii) *K_D_* comparison. (C) A*β*-42 interactions: (i) comparison of contact probabilities under LWS and PPS, and (ii) corresponding *K_D_* values. Blue shaded regions denote primary binding sites observed in earlier experimental and simulation studies, while pink shaded regions indicate secondary interaction regions sampled during coarse-grained simulations.

**Table 1:**
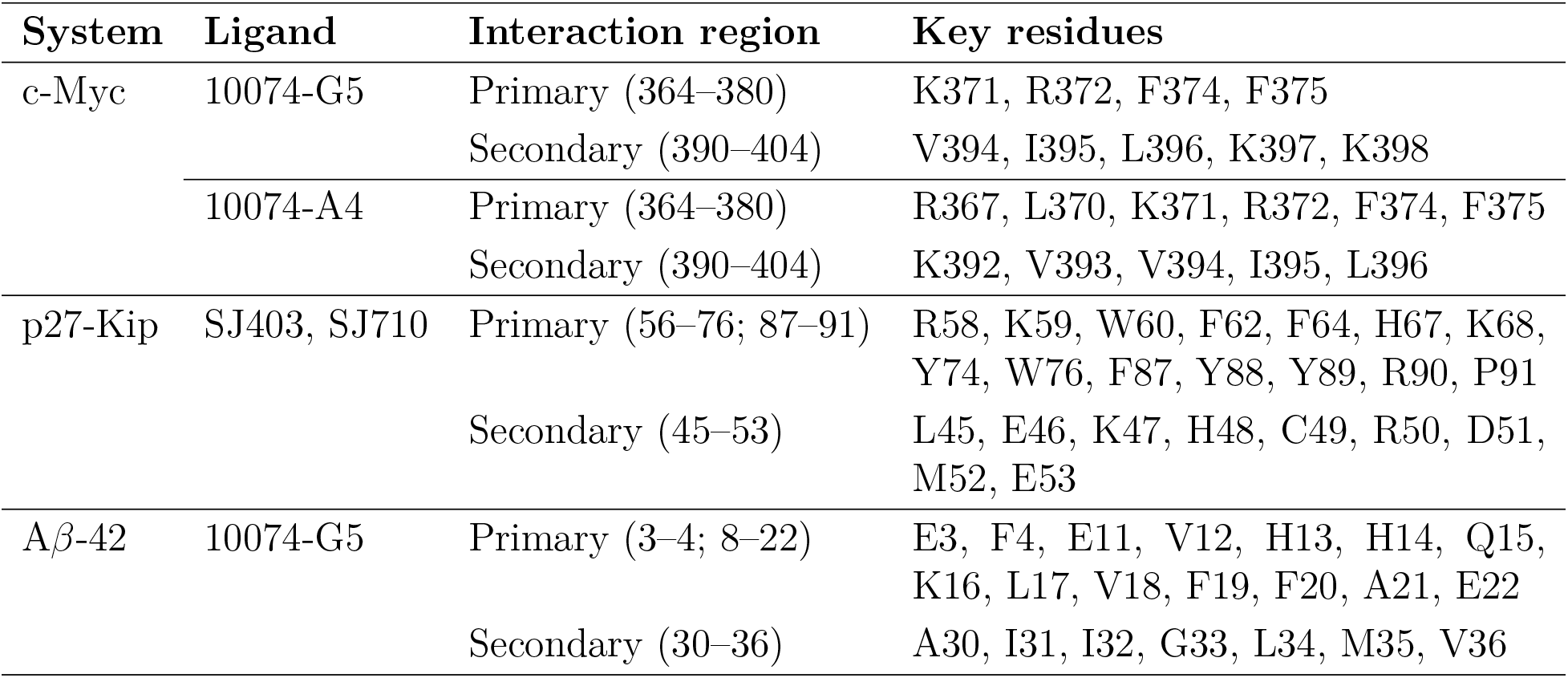
Key residues contributing to primary and secondary interaction regions identified from residue-wise contact probability analysis.

| **System** | **Ligand** | **Interaction region** | **Key residues** |
|---|---|---|---|
| c-Myc | 10074-G5 | Primary (364–380) | K371, R372, F374, F375 |
|  |  | Secondary (390–404) | V394, I395, L396, K397, K398 |
|  | 10074-A4 | Primary (364–380) | R367, L370, K371, R372, F374, F375 |
|  |  | Secondary (390–404) | K392, V393, V394, I395, L396 |
| p27-Kip | SJ403, SJ710 | Primary (56–76; 87–91) | R58, K59, W60, F62, F64, H67, K68, Y74, W76, F87, Y88, Y89, R90, P91 |
|  |  | Secondary (45–53) | L45, E46, K47, H48, C49, R50, D51, M52, E53 |
| A*β*-42 | 10074-G5 | Primary (3–4; 8–22) | E3, F4, E11, V12, H13, H14, Q15, K16, L17, V18, F19, F20, A21, E22 |
|  |  | Secondary (30–36) | A30, I31, I32, G33, L34, M35, V36 |

The primary interaction site for 10074-G5 and the diffuse interaction pattern observed for 10074-A4 overlap with experimentally identified binding regions reported in NMR studies and supported by atomistic simulations,^38–40^ demonstrating agreement between the simulation-derived contact probabilities and experimental observations. Under PPS, the same residue-level contact patterns are preserved (Figure. 5A(ii)), while overall contact probabilities increase across both interaction regions. This strengthening of interactions results in lower dissociation constants while maintaining the relative affinity ordering (10074-G5 *<* 10074-A4) (Figure. 5A(iii)).

For the p27-Kip system, LWS identifies a broad interaction region extending approximately from residues 45–76 together with an additional peak around residues 87–91 (Figure. 5B(i)). Within these regions, residues R58, K59, W60, F62, F64, H67, K68, Y74, and W76 contribute most prominently to ligand binding in the central segment, while residues F87, Y88, Y89, R90, and P91 dominate the C-terminal region (Table 1). These contact patterns are consistent with the diffuse binding behavior typical of intrinsically disordered proteins. Residues 56–76 and 87–91 correspond to experimentally identified primary interaction sites observed in NMR studies^41^ (blue shaded regions), whereas residues 40–54 represent a secondary interaction region sampled in the coarse-grained simulations and consistent with atomistic simulations of SJ403 binding.^42^ Across this interaction landscape, SJ403 displays consistently higher contact probabilities than SJ710, indicating stronger binding affinity (SJ403 *<* SJ710). PPS further amplifies contact probabilities across the same regions (Figure. 5B(ii)) and leads to lower *K_D_* values while preserving the relative ligand affinity ordering (Figure. 5B(iii)).

For the A*β*-42 system, residue-wise contact probability profiles obtained under LWS (*λ* = 0.90) reveal multiple primary interaction regions spanning residues 3–4 and 8–22, with a pronounced maximum around residues 16–20 (Figure. 5C(i), blue shaded regions). Key residues contributing to ligand binding within these regions include E3, F4, E11, V12, H13, H14, Q15, K16, L17, V18, F19, F20, A21, and E22 (Table 1). These segments constitute the main ligand-recognition site for 10074-G5 and display substantially higher contact probabilities than the remainder of the sequence. A secondary interaction region is also observed around residues 30–36 (pink shaded region), which is sampled with lower contact probabilities and reflects more transient binding events. Notably, the primary interaction regions overlap with residues previously reported to undergo signal quenching in NMR experiments and simulations by Heller and co-workers,^43^ further supporting agreement between simulation-derived contacts and experimental observations.

Comparison between LWS and PPS shows that PPS preserves the spatial distribution of both primary and secondary interaction regions while uniformly enhancing contact probabilities across the sequence (Figure. 5C(i) red line). This amplification of contact persistence is particularly evident in the primary binding region and results in a reduced dissociation constant for 10074-G5 relative to LWS (Figure. 5C(ii)).

Across all three systems, the primary interaction regions remain conserved between LWS and PPS, while secondary regions are sampled more prominently under PPS. The consistent increase in contact probabilities under PPS translates into lower *K_D_* values without altering ligand affinity ordering, demonstrating that the optimized LWS parameter (*λ* = 0.90) provides a transferable and physically consistent description of IDP–ligand interactions.

## 4 Discussion

Accurately modeling ligand recognition by intrinsically disordered proteins (IDPs) remains a fundamental challenge due to the highly dynamic and heterogeneous nature of both the protein conformational ensemble and the binding process itself.^1,44^ Unlike folded proteins, IDPs engage ligands through transient, multivalent, and often weak interactions that span extended sequence regions rather than well-defined binding pockets. As a result, force-field balance between protein–protein, protein–ligand, and solvent-mediated interactions plays a critical role in determining binding thermodynamics and kinetics. ^45,46^

In this work, we systematically benchmarked Ligand–Water Scaling (LWS) within a coarse-grained (CG) framework to identify a physically consistent parameter that reproduces experimentally relevant binding affinities and binding sites across diverse IDP–ligand systems. Our results demonstrate that scaling ligand–water interactions provides a direct and interpretable handle on the competition between ligand solvation and protein association, which is a dominant determinant of binding free energies in disordered systems. Excessively weak ligand–water interactions lead to over-stabilized complexes and underestimation of dissociation constants, while overly strong ligand solvation disfavors binding and results in systematic overestimation of *K_D_*. The optimal scaling value, *λ* = 0.90, emerges as a compromise that minimizes systematic bias while preserving ligand affinity ranking across chemically diverse systems.

Importantly, correlation analysis alone is insufficient to assess model performance, as high correlation coefficients can mask systematic over- or underbinding. By examining deviations of simulated *K_D_* values from ideal agreement, we show that LWS at *λ* = 0.90 minimizes global bias, whereas lower or higher scaling values introduce consistent shifts toward overbinding or underbinding, respectively. This observation highlights the importance of combining correlation metrics with absolute error analysis when calibrating CG force-field parameters.^14^

Comparison with Protein–Protein Scaling (PPS) provides an independent validation of the LWS approach. Despite operating on distinct interaction terms, PPS yields dissociation constants comparable to those obtained with LWS at *λ* = 0.90, suggesting that both scaling strategies modulate the same underlying balance between intermolecular attraction and solvation. The agreement between these two conceptually different approaches supports the physical plausibility of the optimized LWS parameter and indicates that ligand-centric scaling can recover similar binding behavior as protein-centric adjustments.

An additional question is whether the stronger binding typically observed under Protein–Protein Scaling (PPS) could be compensated by introducing ligand–water scaling (LWS) within the PPS framework. In principle, such a combined approach may provide a route to rebalance the tendency of PPS to over-stabilize protein–ligand interactions by tuning ligand solvation. However, this would require independent optimization of the LWS parameter within the PPS framework, introducing additional degrees of freedom. Exploration of combined PPS+LWS schemes therefore represents an interesting direction for future work.

Residue-wise contact probability analysis reveals that both LWS and PPS preserve dominant interaction regions across all benchmark and transferability systems, indicating that scaling primarily modulates interaction strength rather than altering binding modes. For *α*-synuclein, c-Myc, p27-Kip, and A*β*-42, primary binding regions are conserved between scaling schemes and across ligands, consistent with experimental and atomistic simulation studies identifying preferred interaction segments in these proteins.^37,47^

An important validation of the optimized Ligand–Water Scaling approach is the accurate recovery of experimentally identified binding regions across all benchmark systems. In c-Myc, p27-Kip, and A*β*-42, the primary interaction regions identified in our simulations overlap with residues previously shown to participate in ligand binding. This agreement indicates that the coarse-grained simulations, despite their reduced resolution, retain sufficient physical fidelity to capture the dominant determinants of IDP–ligand recognition.

At the same time, the appearance of secondary interaction regions, particularly under PPS, warrants further discussion. Coarse-grained models are known to exhibit smoother effective free-energy landscapes compared to atomistic representations, which can reduce kinetic trapping and facilitate broader exploration of conformational space.^19,48^ In the context of IDP–ligand binding, the enhanced sampling of secondary binding regions observed under both LWS and PPS is consistent with increased accessibility of alternative, transient binding configurations rather than a change in dominant binding modes. Importantly, these secondary regions do not replace experimentally validated primary binding sites but instead coexist with them, highlighting the intrinsically dynamic and heterogeneous nature of IDP–ligand interactions.

The consistency between residue-level contact probabilities, ligand residence times, and dissociation constants further supports the mechanistic coherence of the scaling approaches in the case of *α*-synuclein. Increased contact persistence under PPS correlates with longer ligand residence times and lower *K_D_* values, linking microscopic interaction dynamics directly to macroscopic binding thermodynamics. This relationship underscores the utility of CG simulations for dissecting binding mechanisms in systems where traditional structure-based interpretations are insufficient.

The broader interaction profile observed for certain ligands, such as 10074-A4 in the c-Myc system, may reflect weaker or more transient residue-specific contacts, consistent with a more delocalized binding mode frequently observed for small molecules interacting with disordered transcription factors. Such diffuse binding behavior further illustrates the heterogeneous nature of IDP–ligand recognition and emphasizes the importance of ensemble-based descriptions of binding.

Overall, our results demonstrate that carefully calibrated CG scaling strategies can provide quantitative and mechanistic insight into IDP–ligand recognition while retaining computational efficiency. By explicitly benchmarking scaling parameters against multiple systems and metrics, this work establishes a transferable framework for studying disordered protein interactions beyond single-case calibration.

## 5 Conclusions

In this study, we systematically benchmarked ligand–water and protein–protein scaling strategies within a coarse-grained molecular dynamics framework to investigate ligand recognition by intrinsically disordered proteins. By analyzing binding affinities and residue-wise contact probabilities across multiple IDP–ligand systems, we identified Ligand–Water Scaling at *λ* = 0.90 as an optimal and transferable parameter that balances ligand solvation and protein association.

The optimized scaling accurately reproduces experimentally relevant dissociation constants while preserving ligand affinity ranking and sequence-specific interaction patterns. Comparison with Protein–Protein Scaling further validates the physical consistency of the approach and demonstrates that scaling-based corrections can effectively address force-field imbalances in coarse-grained models of disordered proteins.

Importantly, the optimized scaling preserves dominant binding modes across diverse IDP systems while modulating interaction strengths in a physically consistent manner. The ability of coarse-grained simulations to capture both primary binding regions and transient secondary interactions highlights their utility for describing the heterogeneous binding landscapes characteristic of intrinsically disordered proteins.

Overall, this work establishes a validated and transferable framework for modeling ligand recognition by IDPs using coarse-grained simulations. The optimized scaling protocol provides a foundation for future applications, including large-scale ligand screening, mechanistic studies of disordered protein interactions, and integration with multiscale simulation approaches bridging atomistic and coarse-grained representations.

## Supporting Information

Simulation parameters, ligand topologies and supplementary figures are available free of charge.

## 6 Author contributions

B.J. and B.R.D. designed the research; B.R.D. performed the research; B.R.D. analyzed the data; B.R.D. and B.J. jointly wrote the paper.

## 7 Conflicts of interest

The authors declare no competing interest.

## Acknowledgments

This research was supported by the Anusandhan National Research Foundation (ANRF) agency, ANRF/ARG/2025/003888/CS. All the authors acknowledge IACS for supercomputing facilities.

## Notes

### Competing Interest Statement

The authors have declared no competing interest.

