## Supporting Information (PDF) for "Small-Molecule Recognition by Intrinsically Disordered Proteins Using MARTINI 3: A Ligand-Water Scaling Approach"

E-mail: pcbj@iacs.res.in


#### Supporting Information Overview

This Supporting Information provides additional methodological details, convergence analyses, supplementary tables, and figures that support the main findings of the manuscript. Unless stated otherwise, all simulation protocols, analysis procedures, and definitions are consistent with those described in the main text.

#### Additional Methods

##### Water-Octanol Partition free energy

We performed water–octanol partition free energy calculations only for the ligands EPI-7170, LIG-1047, 10074-A4, 10074-G5, SJ403, and SJ710, as the remaining ligands (Ligand 47,

Fasudil, Ligand 23, EPI-002, and LIG-1050) were directly adopted from the Martini3-IDP study.[S1]

The water–octanol partition free energy of the ligand was computed using umbrella sampling simulations in a biphasic Martini 3 coarse-grained system containing hydrated octanol ( 20% water) and bulk water phases. The equilibrated biphasic system was used to generate initial configurations, and the ligand was pulled along the z-axis across the interface using a harmonic restraint applied to the center-of-mass (COM) distance between the ligand and the octanol reference group. Representative configurations were extracted at regular intervals along the reaction coordinate and used as starting points for independent umbrella sampling simulations under NVT conditions. In each window, the ligand position was restrained using a harmonic bias potential, and sufficient overlap between adjacent windows was ensured. The unbiased free energy profile was reconstructed using the Weighted Histogram Analysis Method (WHAM). The water–octanol partition free energy was obtained as the difference between the free energy plateaus corresponding to bulk octanol and bulk water regions:

$$\Delta G_{\mathrm{W \to O}} = G_{\mathrm{octanol}} - G_{\mathrm{water}} \tag{1}$$

This free energy difference was subsequently used to compute the water–octanol partition coefficient. The water–octanol partition coefficient was calculated from the partition free energy using the thermodynamic relationship between free energy and equilibrium constant:

$$\log P = -\frac{\Delta G_{\mathrm{W \to O}}}{2.303\, RT} \tag{2}$$

where $\Delta G_{\mathrm{W \to O}}$ is the transfer free energy from water to octanol, $R$ is the gas constant, and $T$ is the absolute temperature. The reference values for logP were predicted by SwissADME.[S2]

#### Kd Convergence Analysis

The convergence of the dissociation constant ($K_D$) was evaluated by computing a cumulative time series of $K_D(t)$ from molecular dynamics trajectories. At each simulation frame, ligand–protein contacts were identified using a distance cutoff, and continuous binding events were tracked to determine bound and unbound states subject to a minimum residence-time threshold. The cumulative fractions of bound and unbound frames up to time $t$ were used to estimate $K_D(t)$, providing a running measure of the dissociation constant as the simulation progressed. To quantify short-time variability in the cumulative estimate, a rolling-window standard deviation of $K_D$ values was calculated over a fixed number of recent time points. The resulting $K_D(t)$ trajectories were plotted together with shaded bands defined by $K_D(t) \pm \sigma_{\text{local}}(t)$ to visualize the temporal stability of the estimate during the simulation.

### Supplementary Tables

Table S1: SASA and water–octanol partition coefficient validation of ligands.

| Ligand | SASA | | Water–octanol partition coefficients | | |
| --- | --- | --- | --- | --- | --- |
| | AA | CG | logP prediction | logP CG | $\Delta G$ in CG [kJ/mol] |
| Fasudil | $5.53 \pm 0.06$ | $5.45 \pm 0.17$ | 0.28 | -0.65 | $-3.7$ |
| Ligand47 | $6.16 \pm 0.06$ | $6.06 \pm 0.09$ | -0.09 | -0.51 | $-2.9$ |
| Ligand23 | $5.41 \pm 0.10$ | $5.35 \pm 0.17$ | 1.25 | 1.38 | $-7.9$ |
| EPI002 | $8.01 \pm 0.10$ | $7.29 \pm 0.24$ | 3.14 | 3.68 | $-21.0$ |
| EPI7170 | $9.39 \pm 0.21$ | $9.56 \pm 0.32$ | 3.94 | 4.02 | $-23.0$ |
| Ligand1047 | $7.14 \pm 0.04$ | $6.91 \pm 0.08$ | 4.06 | 5.04 | $-28.8$ |
| Ligand1050 | $6.79 \pm 0.05$ | $5.84 \pm 0.18$ | 4.38 | 5.34 | $-30.5$ |
| 10074A4 | $6.69 \pm 0.34$ | $6.37 \pm 0.35$ | 3.33 | 4.34 | $-24.8$ |
| 10074G5 | $6.46 \pm 0.10$ | $5.72 \pm 0.21$ | 2.00 | 1.35 | $-7.6$ |
| SJ403 | $5.73 \pm 0.05$ | $5.64 \pm 0.01$ | 1.28 | 2.40 | $-13.7$ |
| SJ710 | $5.77 \pm 0.05$ | $5.58 \pm 0.73$ | 2.43 | 2.98 | $-17.0$ |

Table S2: Simulation details for LWS and PPS IDP–ligand optimization.

| IDP | Ligand | Side [nm] | $C_{\text{salt}}$ [mM] | Sim length [$\mu$s] | IDP length |
|---|---|---|---|---|---|
| C-term | Fasudil | 7.3 | 50 | 10 | 20 |
| $\alpha$-synuclein | ligand47 | 7.3 | 25 | 10 | 20 |
| | ligand23 | 7.3 | 25 | 10 | 20 |
| AR-NTD | EPI-002 | 13.1 | 20 | 10 | 56 |
| | EPI-7170 | 13.1 | 20 | 10 | 56 |
| p53-TAD | Ligand 1047 | 10.2 | 100 | 10 | 39 |
| | Ligand 1050 | 10.2 | 100 | 10 | 39 |

Table S3: Simulation details for LWS and PPS IDP–ligand transferability assessment.

| IDP | Ligand | Side [nm] | $C_{\text{salt}}$ [mM] | Sim length [$\mu$s] | IDP length |
|---|---|---|---|---|---|
| Full–legnth | Fasudil | 18.3 | 50 | 50 | 140 |
| $\alpha$-synuclein | ligand47 | 18.3 | 25 | 50 | 140 |
| | ligand23 | 18.3 | 25 | 50 | 140 |
| c-Myc | 10074A4 | 13.1 | 100 | 20 | 50 |
| | 10074G5 | 13.1 | 100 | 20 | 50 |
| $\text{p27}^{\text{Kip1}}$ | SJ403 | 14.2 | 100 | 20 | 65 |
| | SJ710 | 14.2 | 100 | 20 | 65 |
| A$\beta$ | 10074G5 | 10.1 | 100 | 15 | 42 |

### Supplementary Figures

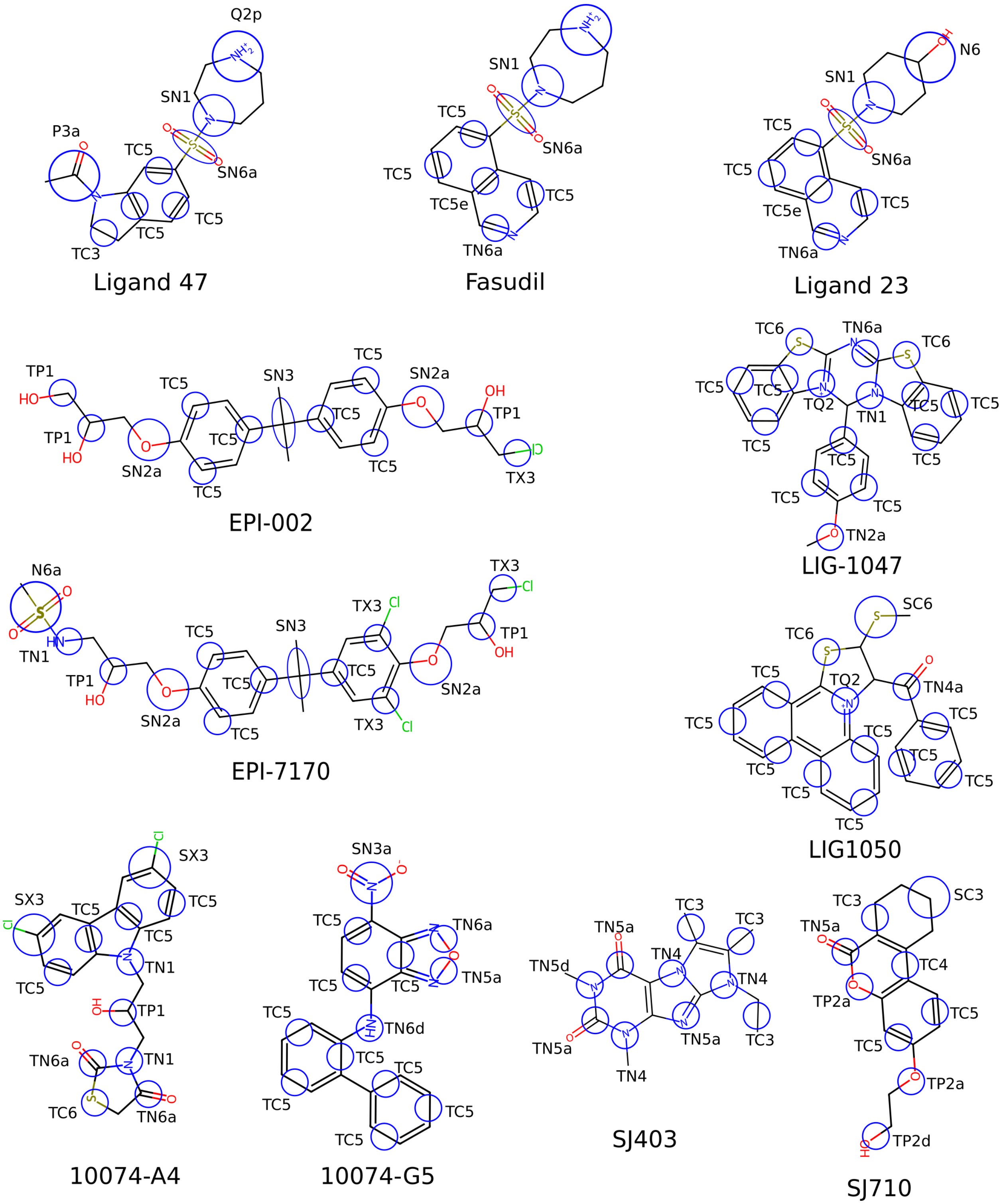



Figure S1: Bead assingments and mapping for ligands

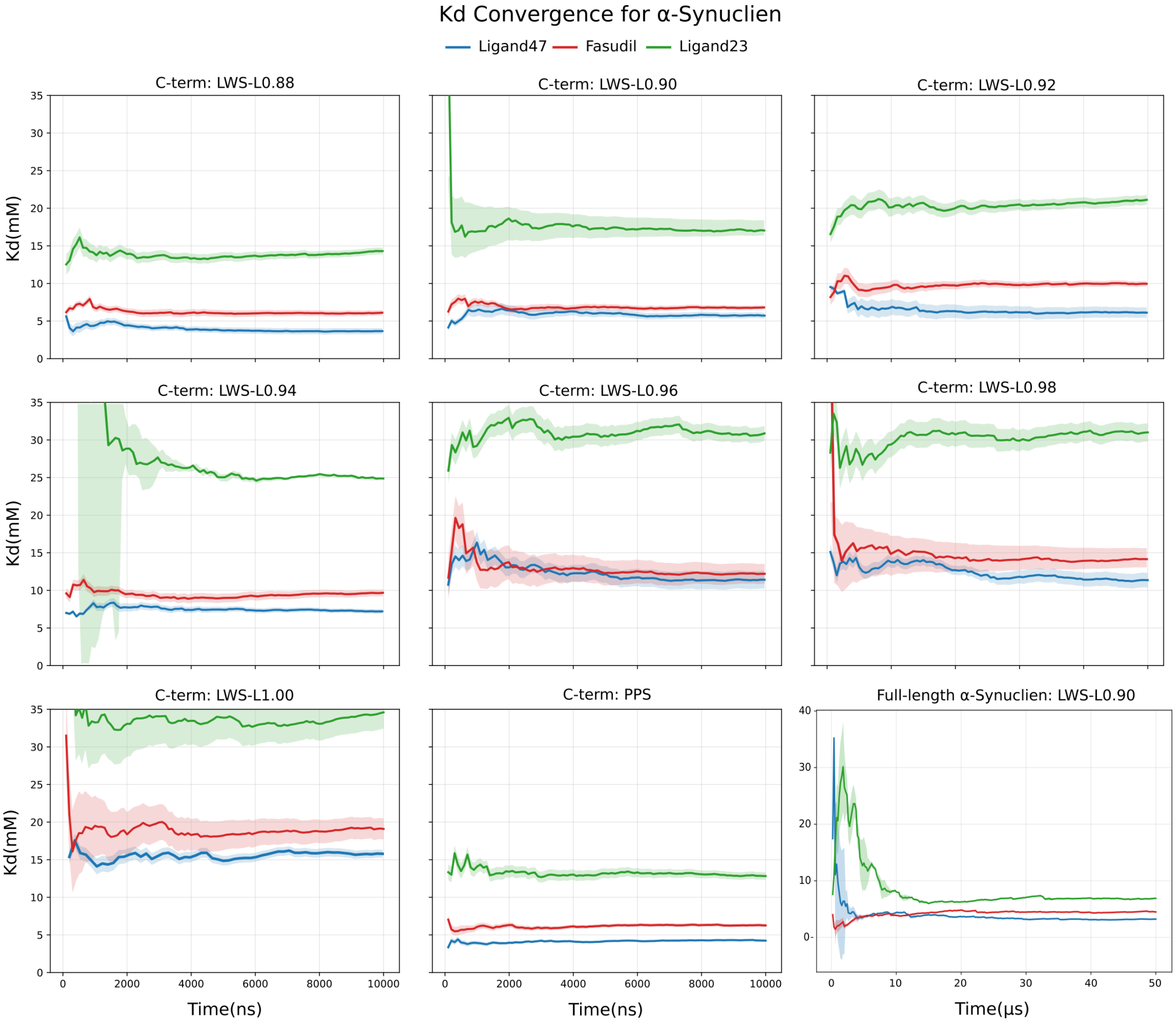


Figure S2: KD convergence for $\alpha$-Synucilen C-terminal under ligand–water scaling (LWS) and protein–protein scaling (PPS) and for Full-lenght $\alpha$-Synucilen under LWS $\lambda$-0.90.
